# Pretrained Decision Models in Bioinformatics: Comparable to Active-Learning Screening, Baseline-Dependent in Cell-Type Annotation, Behind a Trained Mass-Spectrometry Re-scorer

**DOI:** 10.64898/2026.11.27.769672

**Authors:** Mehmet Ali Öztürk, Simon J. Elsässer

**Affiliations:** Institute for Biology, Universität Freiburg, Schänzlestrasse 1, 79104 Freiburg, Germany; Center for Integrative Biological Signalling Studies (CIBSS), University of Freiburg, Schänzlestrasse 18, 79104 Freiburg, Germany

## Abstract

Much of biomedical research rests on small, repeated decisions with a fixed set of answers: whether a study belongs in a systematic review, whether two trial claims contradict each other, which type a cell is, whether a peptide-spectrum match is correct. Pretrained decision models answer such questions without training on the data at hand, but how far they can replace the methods established for each task is unknown. Here we tested two such models, Jev and d3-ultra, against an established tool or, where none exists, published benchmark results. We evaluated four tasks with known answers, ordered from text input to numeric input. On text, the models were usable without any training: in screening for 39 systematic reviews, their reading order showed no detectable difference from the active-learning screener ASReview at the ideal stopping point. In detecting contradictory drug-trial claims, they scored close to the best published model. On gene names, they helped only where a curated marker database was weak: they trailed it in pancreas and led it in heart, by a margin that depended strongly on how the database was applied. On numbers from one mass-spectrometry run they accepted 30 to 55% fewer matches at 1% estimated error than a re-scorer trained on that run. Pretrained decision models are therefore a practical first pass for text-based decisions and worth trying where curated knowledge is thin, but no substitute for a tool trained on the experiment’s own numbers.

## 1 Introduction

Much of biomedical research is made of small decisions repeated many times, each with a fixed set of answers. An expert can make any one of them, but not at the scale the data now demand. A systematic review starts from thousands of titles and abstracts, of which a few percent are eligible [1], and each must be judged in or out. Trial reports appear at a rate that no reader can follow, and each apparent contradiction between them must be judged real or not before evidence can be pooled [2, 3]. Single-cell atlases contain millions of cells, each of which must be given a type [4], and a single proteomics run yields tens of thousands of peptide-spectrum matches, each to be judged correct or wrong [5]. For each of these decisions the field has built a dedicated tool: active-learning screeners for reviews [6], natural-language inference systems for claims [7], marker databases and reference classifiers for cell types [8, 9], and semi-supervised re-scorers for spectra [10, 11]. Several of these tools, such as active-learning screeners, reference classifiers and re-scorers, learn from the data at hand, so they need labels or a run large enough to train on.

Pretrained decision models offer a different route. A decision model is a language model used for closed questions. Instead of writing a free answer like a chatbot, it is given a case and a fixed list of allowed answers and returns a probability for each (Fig. 1a) [12, 13]. A chatbot’s reply is text that must be read or parsed and carries no number to rank by; a decision model’s probabilities can order cases, be cut at a threshold and, if they are reliable, tell a researcher which answers to trust and which to check. The model is trained once, on a broad corpus, and is meant to judge cases it has never seen (zero-shot), so it needs no training on the task. Language models have been tried on several of these tasks one at a time [14, 15, 16], but single-task studies cannot show for which kinds of input such a model can stand in for a specialised tool.

**Figure 1:**
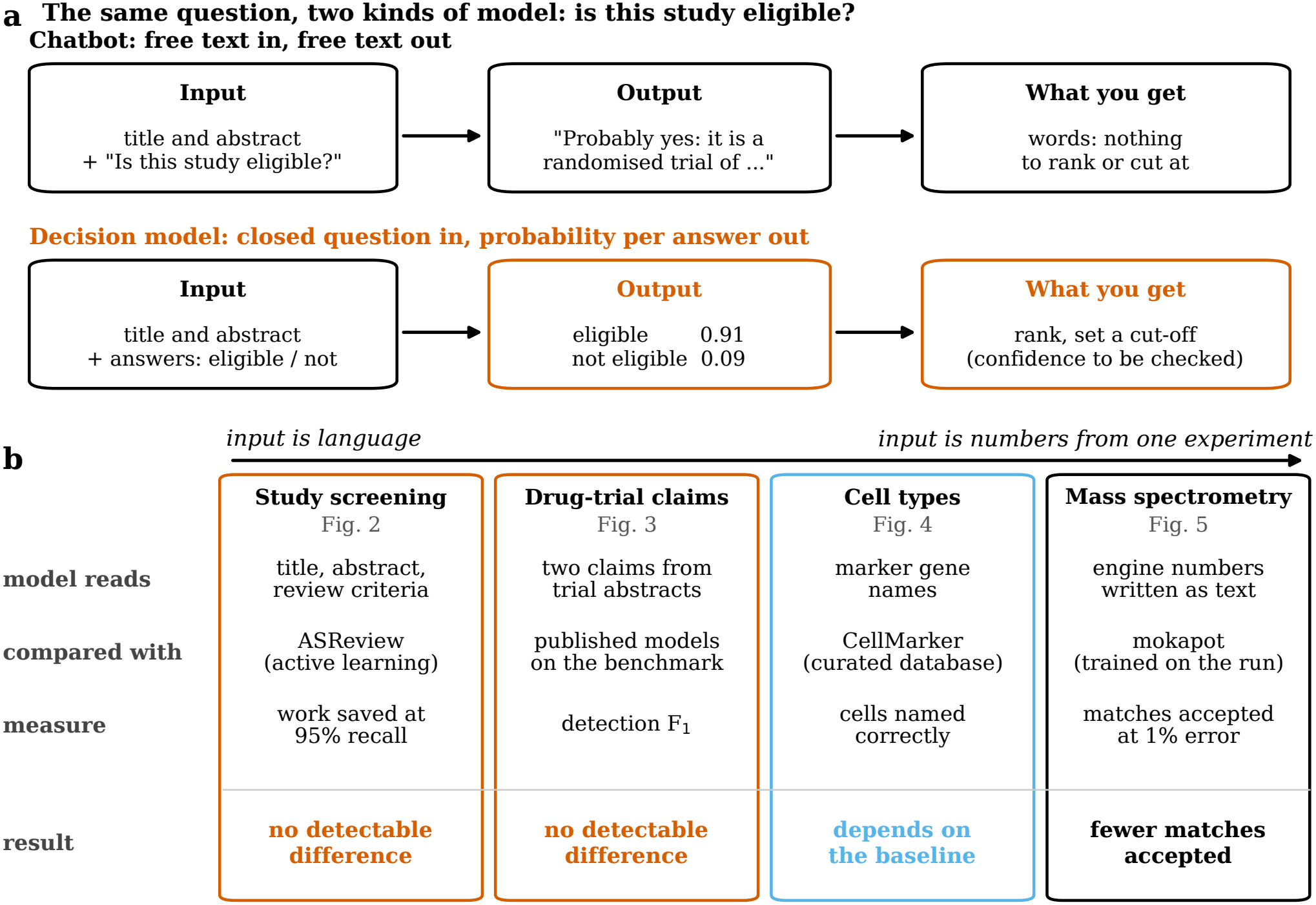
What a decision model is, and the four tests. **a**, The same question put to a chatbot and to a decision model: the chatbot answers in free text, the decision model returns a probability for each allowed answer (the example is the screening question; the probabilities shown are illustrative). **b**, Four tests of Jev 1.13 and d3-ultra, ordered from text input to numeric input. Each column is one test, shown in full in the figure named under its title; rows give what the models read, what they are compared with and the primary measure. The bottom line is Jev’s result, and the box colour groups the tests by that result. Toward the right the input is numbers from one experiment and the comparator is trained on that experiment.

Studies of decision models so far point to input type as a plausible factor. In medicine, Jev scored similarly to a frontier language model on questions about research abstracts but lower on examination questions and much lower on complex diagnostic cases [17], and an open decision model came close to GPT-4 on medical examination questions but trailed supervised models on some predictions from patient records, where its probabilities were also poorly calibrated [18]. On biomedical text tasks with fixed choices, Jev came close to general language models at under 1% of their cost [19], it ranked records for systematic-review screening without labels [20], and on clinical diagnosis it matched frontier language models on short, distinctive complaints but fell well behind on patients with many symptoms [21]. Where the input is a signal or a measurement, such as EEG recordings [22], molecules [23], responses to genetic perturbation [24] or ultrasound images [25], decision models have been trained or adapted on data of that kind rather than used as they come. A separate line of work gives language-model agents whole analyses to plan and run [26, 27]; we look instead at the single, repeated decision inside such analyses. A model trained on language may handle text better than numbers from one experiment, whose scale it has never learned.

We address that question with four controlled tests of two pretrained decision models, Jev and d3-ultra, on public data with known answers. Three tests compare the models with the tool a practitioner would otherwise use; for drug-trial claims, where no dedicated tool was run, the two models are compared with each other and with the models published with the benchmark. The tasks span a gradient from text to numbers: study screening and claim comparison present natural text; cell-type annotation presents gene names, which are words that stand for measurements; peptide-spectrum re-scoring presents numbers written out as text (Fig. 1).

## 2 Approach

Two pretrained decision models were tested, Jev 1.13 [12] and d3-ultra [13], with the same questions. Each test sets the models against the tool a practitioner would otherwise use, on a public dataset with known answers, scored by one measure (Fig. 1b): work saved at 95% recall for screening, F_1_ for drug claims, accuracy for cell types, and matches accepted at 1% estimated error for mass spectrometry. Where no such tool exists, as for drug claims, the models published with the benchmark take its place. Comparisons are paired, and a difference is called not detectable when its 95% interval includes zero, which does not show that the two methods are equal. In the figures Jev is orange, d3-ultra blue, the specialised tool black and baselines without a model grey. Methods describes how each test was run, and the repository holds the exact questions, settings and the results behind every comparison.

## 3 Results

### 3.1 Screening: no detectable difference from active learning

A systematic review must find every study that meets its eligibility criteria, so the team reads the title and abstract of every record a literature search returns, often several thousand, of which only a few percent are eligible. Most of this reading is spent rejecting records, yet a missed eligible study can bias the review, so the convention is to find 95% of the eligible studies while reading as few records as possible. Active-learning screeners such as ASReview [6] serve this goal today. The reviewer labels a few records, the screener trains a classifier on them, moves the records most likely to be eligible to the top of the list and retrains after each new label, so eligible studies turn up early. What the screener cannot tell the reviewer is when to stop. Nobody knows how many eligible studies remain unread, and the usual rule of thumb, a long run of rejected records, gives no guarantee of reaching 95%, although statistical stopping rules have been proposed [28].

A decision model needs neither labels nor training. Given a record’s title and abstract and the review’s eligibility criteria, it returns the probability that the record is eligible, and sorting the records by it gives a reading order from the first record on. We compared this order with ASReview LAB 3.0.8 on 39 completed reviews from SYNERGY+ [29] whose eligible studies are known, scoring both methods on the same held-out records (18,183 records, 577 of them eligible). ASReview started, as in practice, from one eligible and one ineligible record, but was given every record of each review to learn from and learned the labels of the held-out records as it read them, which favours ASReview. The measure is work saved at 95% recall [30], the share of records a reviewer can leave unread while still finding 95% of the eligible ones.

Without any training, both decision models produced a reading order that showed no detectable difference from ASReview’s: Jev and d3-ultra each saved a median 0.74 of the reading and ASReview 0.70 (Fig. 2a,b). These savings assume that the reviewer stops exactly when 95% of the eligible studies have been found, a point nobody can see in advance, so they show the most each ordering could save. In practice a decision model can be stopped at a score cut-off fixed beforehand on separate records of the same review. Stopped in this way, Jev still found 550 of the 577 eligible studies but saved less of the reading (a median 0.64), and d3-ultra’s cut-off stopped too early and found 452. For screening, a decision model can therefore produce a good reading order without the labelling that active learning needs, but a safe point to stop reading remains open for the model as for ASReview.

**Figure 2:**
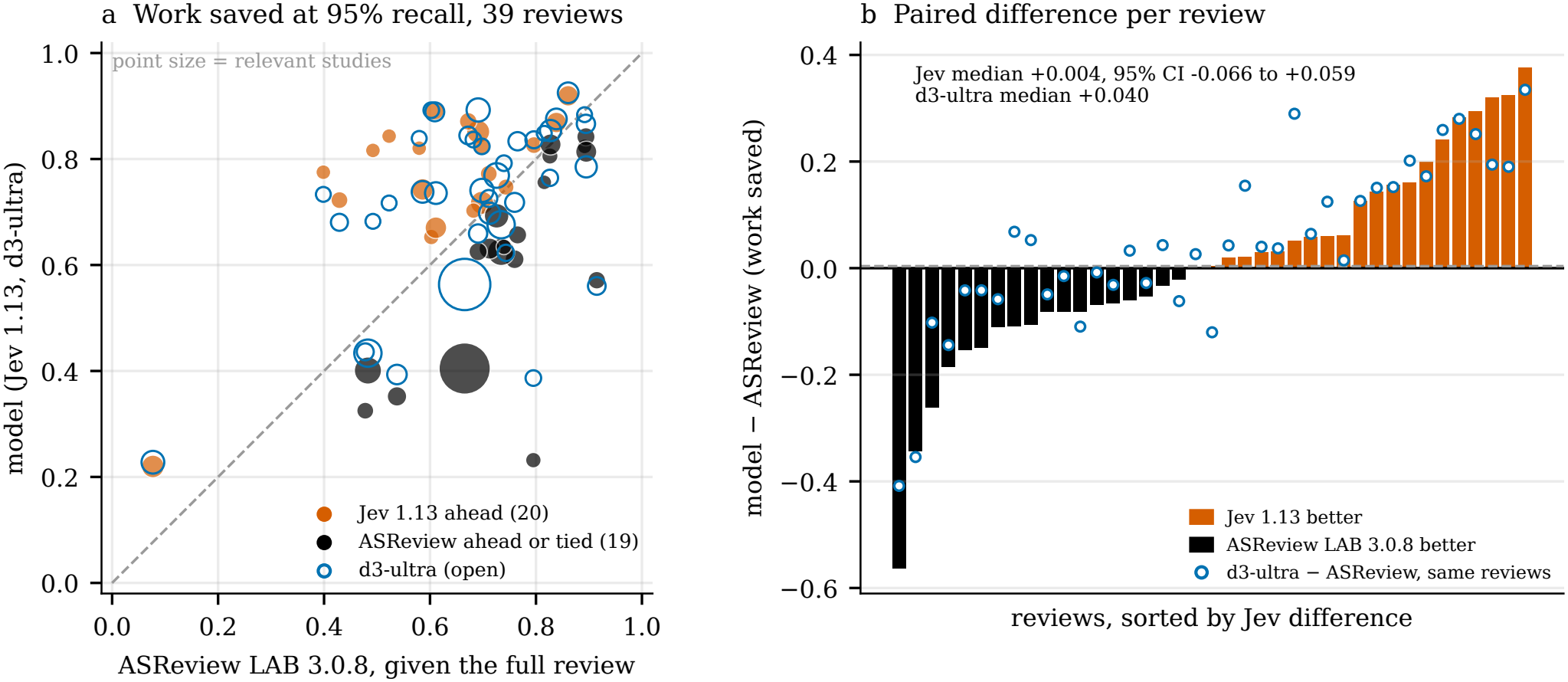
Screening: without training, the decision models order records with no detectable difference from ASReview. Thirty-nine systematic reviews; Jev 1.13 and d3-ultra against ASReview LAB 3.0.8, scored on held-out records at the point where 95% of eligible studies have been read. **a**, Work saved per review, ASReview (*x*) against the models (*y*); point area scales with the number of eligible studies. **b**, The same comparison as one paired difference per review, sorted; dashed line, median.

### 3.2 Drug-trial claims: close to the best published model

Contradictions between trial claims pose a second text problem. Before trial results can be pooled, evidence synthesis must know when two trials of the same drug in the same disease contradict each other, one claim reporting that the drug improved an outcome and the other that it did not or that it did harm. Most apparent contradictions dissolve once populations, doses, comparators or outcomes are compared [31, 32], so each pair has to be read closely, and the number of pairs grows quickly with the number of trials. No established tool exists: reviewers compare claims by hand, and research systems treat the task as natural-language inference, deciding whether one statement contradicts another.

Without a tool to run, the baseline is a benchmark. DrugCon-Bench, released on 12 November 2026, holds 1,731 pairs of claims from randomised-trial abstracts, each labelled by expert annotators as contradictory or not (542 contradictory) [7, 33]. Its authors asked eleven general language models the question directly, and the best reached an F_1_ of 0.793; F_1_ balances finding contradictory pairs against raising false alarms, and 1 is perfect.

A decision model returns the probability that two claims contradict, and we called a pair contradictory when the model rated contradiction the more likely answer. Both decision models scored close to the best published model: Jev reached an F_1_ of 0.796, d3-ultra 0.792 and the best published model 0.793 (Fig. 3). The eleven published models ranged from 0.58 to 0.79, so both decision models sat at the top of that range, with no detectable difference from the strongest published models. The probabilities carried information beyond the yes-or-no verdict, ranking contradictory pairs well above the others (area under the ROC curve 0.94 for Jev and 0.93 for d3-ultra, where 1 is a perfect ranking). For evidence synthesis, a decision model can therefore flag contradicting claim pairs with no detectable difference from the best general language models, leaving the expert to confirm the flagged pairs.

**Figure 3:**
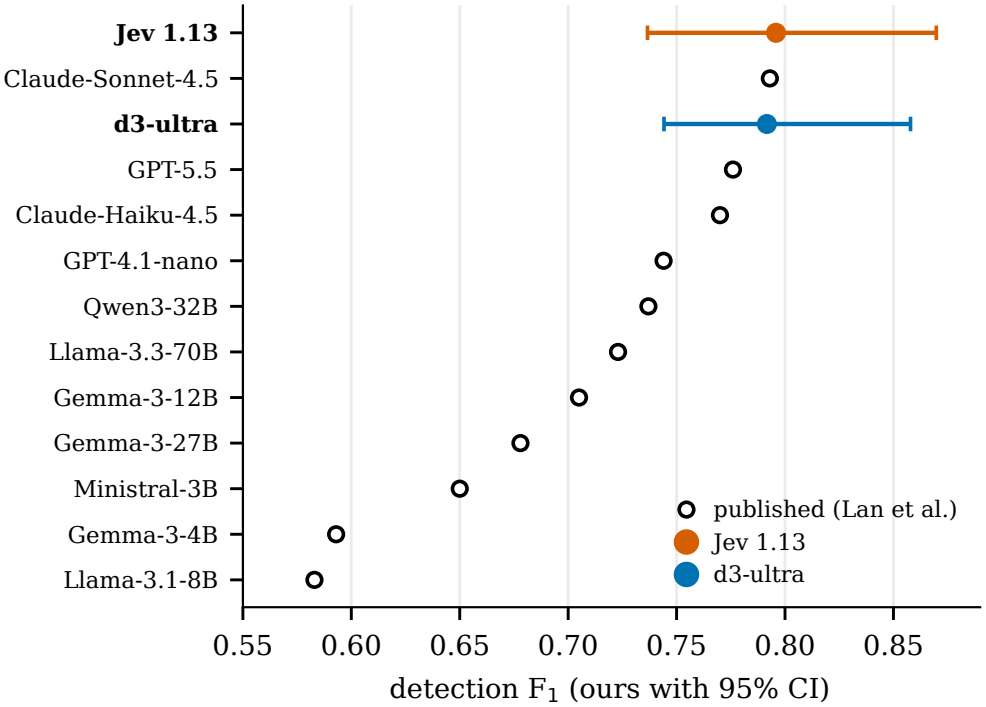
Drug-trial claims: both decision models score close to the best published model. Detection F_1_ on the 1,731 expert-labelled pairs of DrugCon-Bench for Jev 1.13 and d3-ultra (bars: 95% intervals from a bootstrap over the 217 groups of pairs that share an abstract) beside the eleven models published with the benchmark (open circles; values from Lan et al., published without intervals).

### 3.3 Cell types: a gain only where the database is weak

Cell-type annotation sits halfway along our test gradient, because its input is gene names, each standing for an expression measurement. After single-cell RNA sequencing every cell must be named, and a common route uses marker genes, genes whose activity is typical of one cell type: a cell that expresses the markers of a type receives that type’s name. Classifiers trained on an annotated reference of the same tissue name cells best, but need such a reference. Without one, analysts take marker lists from curated databases such as CellMarker 2.0 [8], collected from the literature; such lists are only as complete as the literature behind them, and their coverage differs between tissues.

A decision model has read the same literature. For each candidate gene we asked Jev which of the tissue’s cell types the gene marks; its answers, one probability per type, form a marker list built without a reference and without curation. Both lists were then used in the same way: each cell receives the type whose marker genes it expresses most strongly. The test cells were expert-annotated cells held out from the Tabula Sapiens atlas [4], 2,440 from pancreas, a tissue the database covers well, and 7,075 from heart, one it covers poorly. The measure is accuracy, the share of cells given the same name as the experts gave them.

In pancreas, the database remained the better choice. Because both lists were used the same way, only the lists differ, and the database named 81.8% of cells correctly against 75.6% for Jev (Fig. 4a,b): about six more cells in every hundred received the right name from the curated lists.

**Figure 4:**
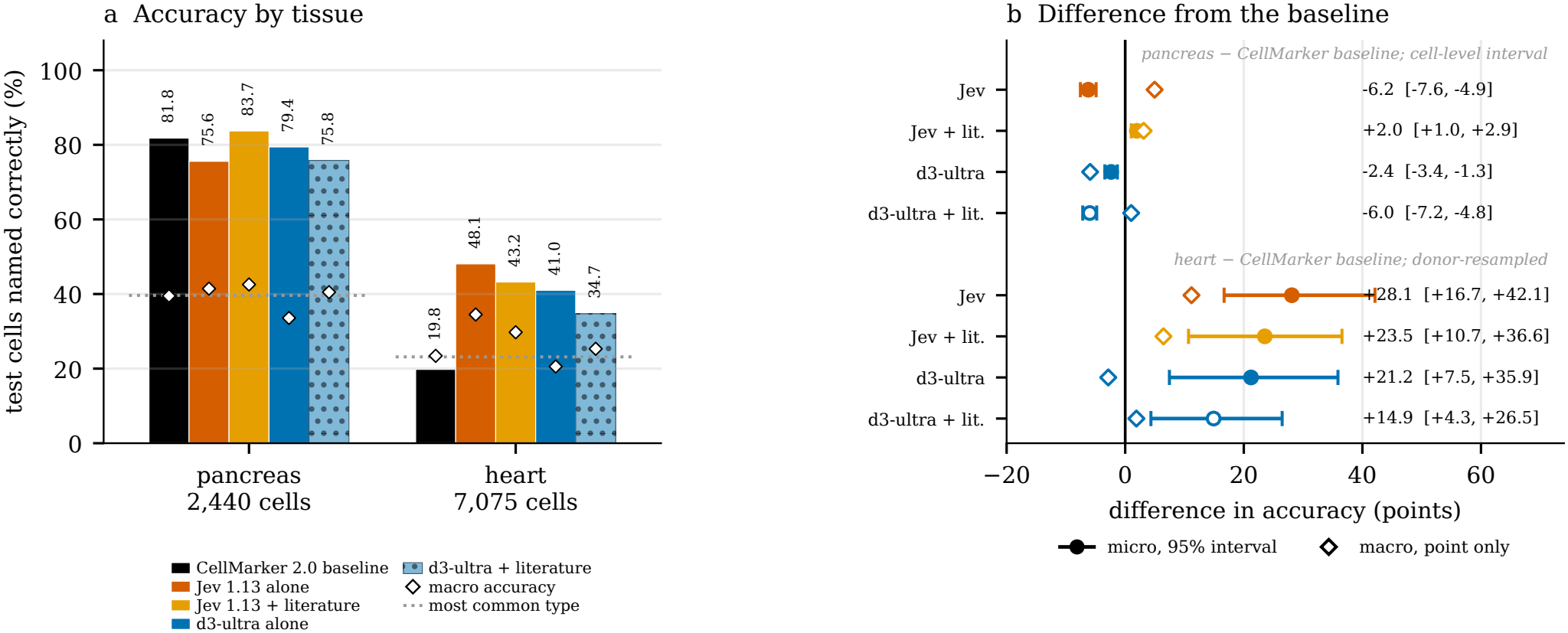
Cell types: Jev gains over CellMarker only where the database baseline is weak. Held-out Tabula Sapiens cells. **a**, Share of test cells named correctly (bars; Jev bars are means of three builds; blue, d3-ultra), macro accuracy (diamonds) and the share obtained by always naming the most common type (dotted). The baseline is the plain marker list in pancreas and the z-score version in heart; “+ literature” adds genes that PubMed articles mention together with each candidate gene. **b**, Difference from the CellMarker baseline in accuracy (points, 95% interval) and macro accuracy (open diamonds), first build. Heart intervals resample the six donors; pancreas intervals treat cells as independent and are too narrow.

Heart shows what the model can add where curated markers are thin. Used exactly as in pancreas, the database lists named almost no heart cells correctly (0.4%). They need a correction there, and with each gene’s expression standardised across the cells before scoring (the z-score version) they named 19.8% (black bar in Fig. 4a). The model lists needed no correction: used as in pancreas, Jev’s named 48.1% of heart cells and d3-ultra’s 41.0%, detectable leads of about 28 and 21 points (Fig. 4a,b). Another correction, dividing each type’s score by the length of its marker list (the size-normalised version), brought the database to 26.8%; Jev stayed about 21 points ahead of it, but with only six donors that lead is not firmly established. A decision model is therefore worth trying where curated markers are thin, not where a good database exists.

### 3.4 Mass spectrometry: behind a rescorer trained on the run

Mass spectrometry closes our test gradient with an input of numbers only. In shotgun proteomics, a search engine matches each recorded spectrum to its best candidate peptide and reports numbers that describe the fit, such as a match score and a mass error. Many matches are wrong, so laboratories accept matches only down to a chosen estimated error rate, here 1%. The rate is usually estimated from decoy peptides, sequences known to be absent [5]; here we estimated it by entrapment [34]. The search database also held the proteins of a plant, *Arabidopsis thaliana*, absent from the human sample, so every match to a plant-only peptide is known to be wrong, and their count, scaled by the relative size of the plant and human databases, estimates the number of wrong matches. At a fixed error rate, more accepted matches means more peptides identified from the same run. Re-scorers such as Percolator and its reimplementation mokapot [10, 11] raise this number: they train a small classifier on each run, using the decoy matches as examples of wrong matches, and combine the engine’s numbers into one better score, provided the run is large enough to train on.

A decision model needs no training, and hence works on a run of any size. We wrote each match as one line listing the search engine output, and let the model return the probability that the match is correct; both models received the same questions. Mokapot on the same run was the baseline, and the search engine’s own score a lower reference that any re-scorer should beat. We chose a human sample with 37,061 matches [35], searched with Sage [36]; each method’s matches were accepted down to 1% estimated error and counted.

The decision models accepted far fewer matches than mokapot: mokapot kept 27,047, Jev 18,906 (30% fewer) and d3-ultra 12,157 (55% fewer), both below the 21,939 kept by the search engine’s own score (Fig. 5a,b). The numbers the models were shown were not the limit, because a classifier trained on the run with only those numbers showed no detectable difference from mokapot. The models also did not help in the two settings where they might have. On small runs, where mokapot cannot be trained, they did not accept reliably more matches than the engine’s score (Fig. 5c), and given to mokapot as one more input, their probabilities did not detectably change its count. For proteomics, a re-scorer trained on the run remains the tool of choice.

**Figure 5:**
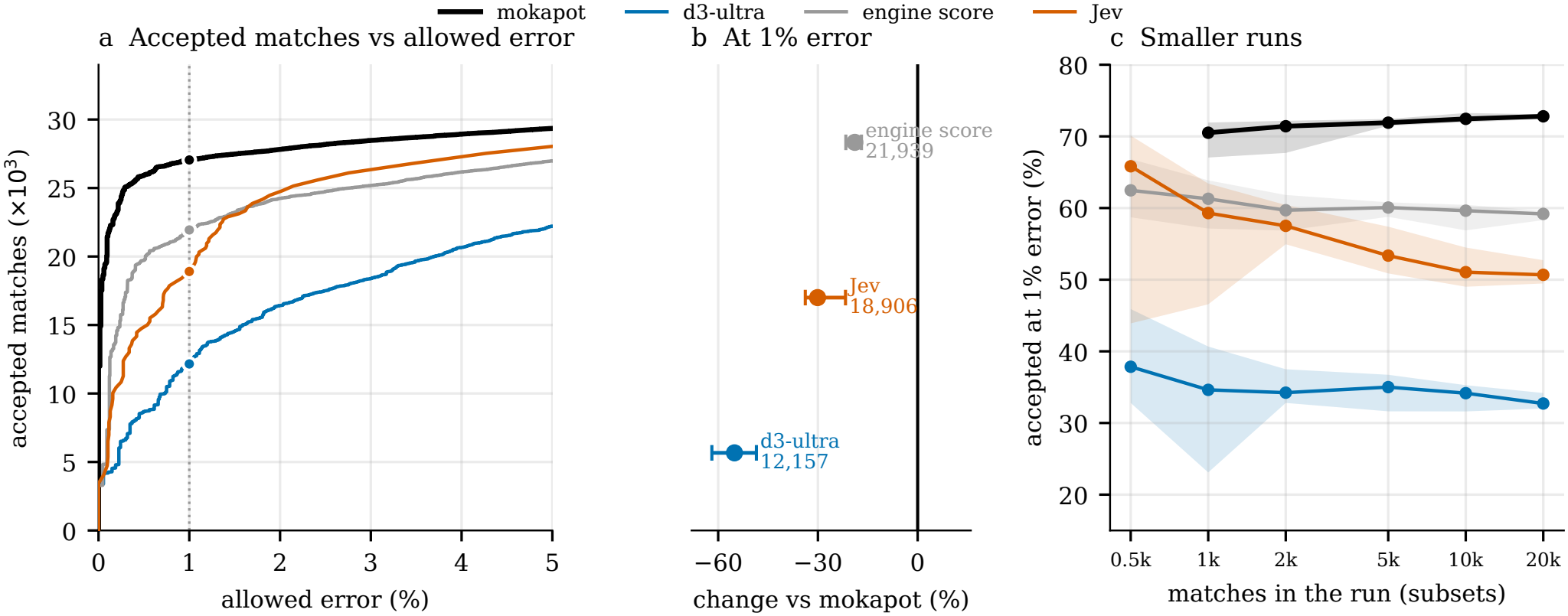
Mass spectrometry: the decision models accept fewer matches than a re-scorer trained on the run. Re-scoring 37,061 peptide-spectrum matches of one human run. **a**, Accepted matches as the allowed error rises; dots mark the 1% level used in the text. **b**, Accepted matches at 1% error relative to mokapot 0.10.0 (vertical line), with 95% bootstrap intervals and counts. **c**, Accepted share at 1% error in random subsets of the run (20 per size; median and interquartile range); mokapot could not be trained on any subset of 500 matches and on 12 of the 20 subsets of 1,000, where it failed or fell back to a single engine number.

## 4 Discussion

Here, we evaluated how far a pretrained decision model can stand in for a specialised tool. In these four tests, the results lined up with the input (Table 1). On text, the models were usable without training: their reading order for screening showed no detectable difference from active learning at the ideal stopping point, and their verdicts on trial claims came close to the best published model. On gene names, they helped only where curated knowledge was thin. On numbers from one experiment, they fell well behind a re-scorer trained on that experiment. The comparators change along the same axis, being trained on the run itself toward the numeric end, so the ordering describes these four tests rather than isolating input type.

**Table 1:** The four tests at a glance. One headline number per test for the two decision models and the comparator. Bold marks the highest value in each row and does not by itself mean a detectable difference.

| Test | Measure | Compared with | Jev | d3-ultra | Comparator | Take-home |
|---|---|---|---|---|---|---|
| Study screening | work saved at 95% recall | ASReview, an active-learning screener | **0.74** | **0.74** | 0.70 | no detectable difference at the ideal stopping point, without training |
| Drug-trial claims | F<sub>1</sub> | best published model on the benchmark | **0.796** | 0.792 | 0.793 | no detectable difference from the best published model |
| Cell types, pancreas | cells named correctly | CellMarker 2.0, a curated database | 75.6% | 79.4% | **81.8%** | behind where the database is good |
| Cell types, heart | cells named correctly | CellMarker 2.0, z-score version | **48.1%** | 41.0% | 19.8% | ahead of the usual use of the database where it is weak |
| Mass spectrometry | matches accepted at 1% error | mokapot, trained on the run | 18,906 | 12,157 | **27,047** | behind a trained re-scorer |

Earlier studies tested language models on single tasks: reading abstracts for screening [15], annotating cell types from marker genes [14], and classifying tabular data [16, 37]. Setting four tasks side by side, each against the tool a practitioner would use, suggests a pattern that no single test can show: in these tests, the further the input moved from language toward measurements, the less a model trained on language added. The heart result also shows how much such comparisons depend on the comparator: a gain over a weak baseline shrank against a stronger one.

Other evaluations of decision models fit this pattern. Two are closest to our text cases. Jo et al. ranked screening records with Jev without labels and found it ahead of a free ranker, while stopping safely still required screening decisions [20], the open question our screening result leaves; their reviews and protocol differ from ours, so the numbers are not comparable. Chen et al. found Jev competitive with general language models on biomedical text tasks with fixed choices [19]. Where the input demands more synthesis, decision models fell behind: Jev trailed frontier language models on diagnosis from many symptoms [21] and on complex diagnostic cases [17], and an open decision model trailed supervised models on some predictions from patient records [18], much as our models trailed the trained re-scorer on spectra. On patient records the open model’s probabilities were also poorly calibrated until a recalibration fitted on 50 to 200 local examples corrected them [18]; a small amount of local fitting of this kind may also narrow the gap on numeric inputs, which we did not test. Studies that reached signals and measurements trained or adapted a decision model on such data [22, 23, 24, 25], consistent with our finding that a model used as it comes falls behind a re-scorer trained on the run.

The four tests also clarify how a decision model is best used. In each, the model made one narrow decision inside an existing analysis (which record to read next, whether two claims conflict, which cell type a gene marks, whether a match is correct) and was judged against the tool that step normally uses; a model that falls short is then caught by the comparison before it changes a result. The check matters for a second reason: decision models can be swayed by wording. When irrelevant labels or pressure cues were added to clinical cases, decision models changed 13.4 more decisions per 100 than with neutral wording, and a language model 14.0, while pairing the two reduced these changes [38]. The same step-by-step check fits agents that plan and run whole bioinformatics analyses, which still fail at many steps [27]: a decision model checked against the usual tool for one step could be one of the tools they call [26].

The tests share limits. Each rests on one version of each model and one dataset per task, the mass-spectrometry test on a single run, and the comparators and measures differ between tasks, so the results may not carry over to other models or data. Each model was also compared with one established tool per task, not with every alternative, such as dedicated cell-type annotation tools [39] or re-scorers that add predicted spectra [40, 41]. Finally, the models may have met some of the test material during training [42]. Their training data are not disclosed, and most of what we tested is public: the reviews, the trial abstracts and the literature behind the marker databases. Recall and judgement are hard to tell apart in such a setting, most of all for cell types, where a marker list is by nature the accumulated knowledge of the field and a curated database draws on the same literature. We therefore report how the models perform against the usual tool, which is what a practitioner would see, and leave open where that performance comes from.

For the many small judgements biomedical research depends on, a pretrained decision model is worth trying where the input is text or where curated knowledge is thin, provided it is compared with the user’s usual tool on the user’s own task. Where the input is numbers from one experiment large enough to train on, a tool trained on that experiment remains the better choice.

## 5 Methods

### 5.1 Decision models and queries

Two decision models were used, Jev 1.13 (Type-Safe System One [12]) and d3-ultra (vLLM Semantic Router [13]), both through their web services and with the same requests. A request describes the case in short text fields and asks one or more questions, each with a fixed set of allowed answers. The model returns a probability for each allowed answer, or a score between 0 and 1. Neither service offers settings such as a temperature or a random seed, and repeated calls gave stable answers: asked twice, 200 drug-claim pairs received the same verdict in 99.5% of cases from Jev and in all cases from d3-ultra. The tests were first run with Jev, and d3-ultra was added afterwards with the same questions. All answers were stored, so every result can be rebuilt without calling the models again. The exact questions, a worked example for each test and the code are in the repository.

### 5.2 Study screening

The data were 39 systematic reviews from SYNERGY+ [29], each with titles, abstracts, eligibility criteria and final inclusion decisions. The records of each review were split at random into parts for development and for testing, and all results come from the test parts (18,183 records, 577 of them eligible). For each record the models read the title, the abstract and the review’s eligibility criteria and scored whether the record should go on to full-text review. This score ordered the records. The pre-set cut-off of a review was the highest score that still found 95% of the eligible studies among its development records, and it was applied unchanged to the test records.

The comparator was ASReview LAB 3.0.8 [6], run once per review in simulation mode from one eligible and one ineligible record. The measure is work saved at 95% recall [30]: the share of records left unread at the point where 95% of the eligible records have been found, minus 0.05.

### 5.3 Drug-trial claims

DrugCon-Bench [7] pairs claims from randomised-trial abstracts on the same drug and disease. It holds 1,731 pairs, of which 542 contradict each other. The benchmark’s labels started from pairs flagged by one of the published models, which annotators then checked and extended. Each pair was put to the models as one question with two answers, that the claims contradict or that they can coexist, worded after the benchmark authors’ own prompt. A pair was called contradictory when that answer had the higher probability, a rule fixed before any run. The measure is F_1_ for the contradictory pairs, computed with the authors’ evaluation code. The scores of the eleven published models were taken from the benchmark paper, using for each model the better of its two prompts. They were published without intervals and are treated as fixed values.

### 5.4 Cell types

Expert-annotated cells of pancreas and heart came from Tabula Sapiens [4], and a fifth of each cell type was held out for testing (2,440 pancreas and 7,075 heart cells). The candidate genes were the CellMarker 2.0 [8] markers of each tissue’s cell types. For each gene the models were asked which of the tissue’s cell types it marks, or none of them, and the returned probabilities form a table of genes by cell types that takes the place of the database list. Each cell then received the type whose marker genes carried the largest share of its expression, by the same rule for the model and database lists.

Applied in this way, the database list assigned almost all heart cells to one type, so for heart it was also scored in two further ways. The z-score version standardises each gene’s expression across the test cells before scoring. The size-normalised version, added after the first results were seen, divides each type’s score by the number of genes listed for it. Each model built its list three times; the text reports the average, and comparisons with the database use Jev’s first build. Figure 4 also shows a second arm in which genes often mentioned together with each gene in the literature were added to the question.

### 5.5 Mass spectrometry

One run of a human cell line from a public dataset [35] was searched with Sage [36], using standard tryptic settings, against the human proteins together with the proteins of a plant, *Arabidopsis thaliana*, which cannot be in the sample. The search gave 37,061 matches to real sequences. Each match was put to the models as one yes-or-no question listing the search engine’s numbers for that match, such as scores, mass errors, matched fragments and explained signal. The models never saw the peptide sequence, the species or any re-scorer output, and the probability of “yes” ranked the matches.

The comparator was mokapot 0.10.0 [11], trained on the run with its standard inputs. Two further checks used the same run: a classifier trained on only the numbers the models saw, and mokapot given each model’s probability as one more input. For the small-run test, mokapot was retrained on random subsets of 500 to 20,000 matches, 20 per size.

The error among accepted matches was estimated by entrapment [34]. A match to a plant protein must be wrong, so the number of such matches, scaled for the sizes of the two protein sets, estimates how many accepted human matches are wrong. Each method’s matches were accepted down to the score at which this estimate reached 1%.

### 5.6 Statistics

All comparisons are paired. Intervals are 95% bootstrap intervals, obtained by resampling the unit that carries the dependence: the review for screening, the group of pairs that share abstracts for drug claims, the donor for heart (approximate with only six donors [43]) and the match for mass spectrometry. The pancreas data carry no donor labels, so that interval was computed over cells. A difference is called not detectable when its interval includes zero, which does not show that the methods are equal. Intervals are descriptive and were not adjusted for the number of comparisons. The stored results behind every comparison, and the code that computes its interval, are in the repository.

## Acknowledgements

We thank Adrianna Vandeuren for valuable feedback. This work was supported by the Claude AI for Science program (Anthropic). S.J.E. was supported by Carl-Zeiss-Stiftung, Germany.

## Data and code availability

The mass-spectrometry spectra are attached to the repository as a release. Single-cell expression files larger than 50 MB are listed with size and checksum for download rather than shipped. Data, code and paper source: https://github.com/oeztuerkmehmetali-del/decision-model-benchmark.

## References

[1] Borah R, Brown AW, Capers PL, Kaiser KA. Analysis of the time and workers needed to conduct systematic reviews of medical interventions using data from the PROSPERO registry. BMJ Open 7:e012545 (2017). doi:10.1136/bmjopen-2016-012545

[2] Bastian H, Glasziou P, Chalmers I. Seventy-five trials and eleven systematic reviews a day: how will we ever keep up? PLoS Med 7:e1000326 (2010). doi:10.1371/journal.pmed.1000326

[3] Ioannidis JPA. Contradicted and initially stronger effects in highly cited clinical research. JAMA 294:218–228 (2005). doi:10.1001/jama.294.2.218

[4] Tabula Sapiens Consortium. The Tabula Sapiens: a multiple-organ, single-cell transcriptomic atlas of humans. Science 376:eabl4896 (2022). doi:10.1126/science.abl4896

[5] Elias JE, Gygi SP. Target-decoy search strategy for increased confidence in large-scale protein identifications by mass spectrometry. Nat Methods 4:207–214 (2007). doi:10.1038/nmeth1019

[6] van de Schoot R, et al. An open source machine learning framework for efficient and transparent systematic reviews. Nat Mach Intell 3:125–133 (2021). doi:10.1038/s42256-020-00287-7

[7] Lan M, Menke J, Liu S, Lu Z, Kilicoglu H. Detecting contradictory evidence on drug-disease associations at scale. medRxiv, 12 Nov 2026. doi:10.64898/2026.11.11.26367856

[8] Hu C, et al. CellMarker 2.0: an updated database of manually curated cell markers in human/mouse and web tools based on scRNA-seq data. Nucleic Acids Res 51:D870–D876 (2023). doi:10.1093/nar/gkac947

[9] Abdelaal T, et al. A comparison of automatic cell identification methods for single-cell RNA sequencing data. Genome Biol 20:194 (2019). doi:10.1186/s13059-019-1795-z

[10] Käll L, Canterbury JD, Weston J, Noble WS, MacCoss MJ. Semi-supervised learning for peptide identification from shotgun proteomics datasets. Nat Methods 4:923–925 (2007). doi:10.1038/nmeth1113

[11] Fondrie WE, Noble WS. mokapot: fast and flexible semisupervised learning for peptide detection. J Proteome Res 20:1966–1971 (2021). doi:10.1021/acs.jproteome.0c01010

[12] TypeSafe AI. Jev (System One model) documentation. Model used: jev-1.13.0. https://docs.typesafe.ai (accessed 20 Nov 2026).

[13] vLLM Semantic Router project. d3-ultra (decision model). Hugging Face (2026). https://huggingface.co/vllm-sr/d3-ultra (accessed 23 Nov 2026).

[14] Hou W, Ji Z. Assessing GPT-4 for cell type annotation in single-cell RNA-seq analysis. Nat Methods 21:1462–1465 (2024). doi:10.1038/s41592-024-02235-4

[15] Guo E, Gupta M, Deng J, Park YJ, Paget M, Naugler C. Automated paper screening for clinical reviews using large language models: data analysis study. J Med Internet Res 26:e48996 (2024). doi:10.2196/48996

[16] Hegselmann S, et al. TabLLM: few-shot classification of tabular data with large language models. In Proc. AISTATS, PMLR 206:5549–5581 (2023). 2210.10723

[17] Madrid-García A, Merino-Barbancho B. Jev in Medicine: a benchmark evaluation. arXiv 2609.34024 (2026). doi:10.48550/arXiv.2609.34024

[18] Lee SA, Sha J, Jeong M, Pan Y, Chiang JN. MedJev: evaluating zero-shot System-One decision making in medicine. arXiv 2610.36006 (2026). doi:10.48550/arXiv.2610.36006

[19] Chen AF, Yang A, Guth DR, Berl FM, Guth SC, Yuan W. Evaluation of System One models on biomedical texts. medRxiv, 17 Nov 2026. doi:10.64898/2026.11.15.26368126

[20] Jo T, Lee D, Lee L. Label-free, low-cost AI ranking for systematic review screening. medRxiv, 19 Oct 2026. doi:10.64898/2026.10.09.26365173

[21] Deobhakta A, Chang JS, Chen RWS, Jaipalli S, Pinhas A, Tai TYT, Rosen R. Do calibrated-probability claims hold up in clinical diagnosis? A pre-registered evaluation of a decision model against frontier language models. medRxiv, 11 Oct 2026. doi:10.64898/2026.10.09.26365153

[22] Hou D, Yamada KD. EEGJev: a System One decision model and benchmark for multi-task EEG question answering. arXiv 2611.32100 (2026). doi:10.48550/arXiv.2611.32100

[23] Lu K, Li J, Bian Y. MolReJev: decision models are in-context molecular predictors. arXiv 2611.28965 (2026). doi:10.48550/arXiv.2611.28965

[24] Sheng X, et al. S1Pert: scalable target-specific gene response prediction with System-One intelligence. arXiv 2611.17705 (2026). doi:10.48550/arXiv.2611.17705

[25] Heidari M, et al. Every pixel is an option: a System One model for medical ultrasound biometry. arXiv 2611.03360 (2026). doi:10.48550/arXiv.2611.03360

[26] Hu J, Lin Z, Li K, Zhang H. DrugCoding: a scientific programming agent for drug discovery. arXiv 2611.13651 (2026). doi:10.48550/arXiv.2611.13651

[27] Shaked G, Nagisetty S. OmicsBench: a long-horizon multi-turn benchmark of AI agents on research-study-scale bioinformatics. arXiv 2610.21074 (2026). doi:10.48550/arXiv.2610.21074

[28] Callaghan MW, Müller-Hansen F. Statistical stopping criteria for automated screening in systematic reviews. Syst Rev 9:273 (2020). doi:10.1186/s13643-020-01521-4

[29] De Bruin J, et al. SYNERGY dataset v1.0. doi:10.34894/HE6NAQ; Westerbeek E, et al. SYNERGY+ v3.0. doi:10.34894/ddcvcv.

[30] Cohen AM, Hersh WR, Peterson K, Yen PY. Reducing workload in systematic review preparation using automated citation classification. J Am Med Inform Assoc 13:206–219 (2006). doi:10.1197/jamia.M1929

[31] Rothwell PM. External validity of randomised controlled trials: “To whom do the results of this trial apply?” Lancet 365:82–93 (2005). doi:10.1016/S0140-6736(04)17670-8

[32] Alamri A, Stevenson M. A corpus of potentially contradictory research claims from cardiovascular research abstracts. J Biomed Semantics 7:36 (2016). doi:10.1186/s13326-016-0083-z

[33] Lan M. DrugCon_Drug_Contradiction (code and data). GitHub (2026), commit 2c2d5f5.

[34] Wen B, et al. Assessment of false discovery rate control in tandem mass spectrometry analysis using entrapment. Nat Methods 22:1454–1463 (2025). doi:10.1038/s41592-025-02719-x

[35] Chick JM, et al. A mass-tolerant database search identifies a large proportion of unassigned spectra in shotgun proteomics as modified peptides. Nat Biotechnol 33:743–749 (2015). doi:10.1038/nbt.3267

[36] Lazear MR. Sage: an open-source tool for fast proteomics searching and quantification at scale. J Proteome Res 22:3652–3659 (2023). doi:10.1021/acs.jproteome.3c00486

[37] Hollmann N, et al. Accurate predictions on small data with a tabular foundation model. Nature 637:319–326 (2025). doi:10.1038/s41586-024-08328-6

[38] Omar M, Ramaswamy A, Sakhuja A, et al. Decision-only medical AI: early evidence and pairing with language models. medRxiv, 24 Oct 2026. doi:10.64898/2026.10.21.26366149

[39] Ianevski A, Giri AK, Aittokallio T. Fully-automated and ultra-fast cell-type identification using specific marker combinations from single-cell transcriptomic data. Nat Commun 13:1246 (2022). doi:10.1038/s41467-022-28803-w

[40] Gessulat S, et al. Prosit: proteome-wide prediction of peptide tandem mass spectra by deep learning. Nat Methods 16:509–518 (2019). doi:10.1038/s41592-019-0426-7

[41] Declercq A, et al. MS2Rescore: data-driven rescoring dramatically boosts immunopeptide identification rates. Mol Cell Proteomics 21:100266 (2022). doi:10.1016/j.mcpro.2022.100266

[42] Sainz O, et al. NLP evaluation in trouble: on the need to measure LLM data contamination for each benchmark. In Findings of EMNLP, 10776–10787 (2023). 2310.18018

[43] Field CA, Welsh AH. Bootstrapping clustered data. J R Stat Soc B 69:369–390 (2007). doi:10.1111/j.1467-9868.2007.00593.x

